# Engineering a Dynamic 3D Fibrin-Based Model of Osteosarcoma Hematogenous Dissemination and Metastatic Seeding

**DOI:** 10.64898/2026.12.04.771456

**Authors:** Haley M. Neumiller, Avery G. Nguyen, Nikolaos Pipis, Sriya Sagi, Gisele Charpentier, Mackenzie Burr, Rameshwar R. Rao

## Abstract

Osteosarcoma (OS) is the most common primary malignant bone tumor in adolescents and young adults, with metastatic disease the primary cause of treatment failure. Few 3D biomaterial models reproduce the successive extracellular environments tumor cells encounter as they transit from a provisional, coagulation-derived matrix to the extracellular matrix (ECM) of a secondary site. We developed a sequential fibrin–collagen (FIB–COL) biomaterial platform that couples dynamic culture of a cell-laden provisional matrix with subsequent transfer onto a distinct secondary matrix, modeling selected features of hematogenous dissemination and metastatic seeding. Human 143B OS cells were encapsulated in FIB hydrogels and maintained under static conditions or exposed to flow in a spinner-flask bioreactor for 24 h, then transferred onto type I COL hydrogels for an additional 72 h. Computational fluid dynamics simulations characterized the bioreactor’s bulk hydrodynamic environment, and acellular FIB hydrogels were characterized by dynamic mechanical analysis and confocal reflectance microscopy. FIB hydrogels retained their fibrillar network and macroscopic integrity under flow despite greater compaction than static controls. Flow-exposed constructs contained markedly fewer cells and lower ATP content at the end of dynamic culture, consistent with substantial cell loss during flow. After subsequent COL culture, constructs with prior flow exposure exhibited greater nuclear abundance and ATP content but a lower proportion of Ki67-positive cells. This platform establishes a biomaterials-based New Approach Methodology in which flow exposure and ECM transition can be manipulated as independent variables, and shows OS metabolic activity shifts between dynamic and secondary-matrix phases of culture.

## 1. INTRODUCTION

Less than 20% of patients with metastatic or recurrent osteosarcoma (OS) survive five years, with pulmonary metastasis representing the primary cause of disease-related mortality.^(1),(2)^ Despite advances in multimodal therapy for localized tumors, outcomes following metastatic progression have not improved significantly over the past several decades, highlighting the need to identify mechanisms that enable OS cells to disseminate and establish disease at distant sites. While the biology of primary and established metastatic tumors has been extensively investigated, the intermediate stages of metastatic dissemination remain comparatively understudied and difficult to recapitulate experimentally. Improved models of these transient stages are needed to identify factors that enable OS cells to successfully complete the metastatic cascade.

During hematogenous metastasis, OS cells encounter a sequence of distinct biological and physical environments. Following their escape from the primary tumor and intravasation into the vasculature, circulating tumor cells must persist within the bloodstream, withstand fluid-induced mechanical forces, arrest within distant vascular beds, and ultimately seed a secondary site.^(3),(4)^ The coagulation system, and fibrin (FIB) in particular, has been implicated in this period of vascular transit.^(5),(6)^ A clinical study conducted nearly five decades ago suggested a relationship between coagulation and OS metastasis, reporting improved outcomes in patients treated with warfarin.^(5)^ The investigators proposed that FIB deposition around circulating tumor cells may facilitate metastatic establishment and that anticoagulation could disrupt this process. Experimental models have demonstrated that fibrinogen deficiency reduces pulmonary metastasis without altering initial tumor-cell arrest or the growth of established metastatic foci, suggesting a specific role for FIB during the transition between vascular transit and metastatic establishment.^(6)^ FIB may therefore function as a provisional extracellular matrix during hematogenous dissemination, supporting the sustained adhesion and survival of circulating tumor cells before they encounter the extracellular matrix of a secondary site.^(6)^ Despite these observations, how OS cells respond to the mechanical forces encountered during circulation, and whether this environment influences subsequent tumor cell behavior following metastatic seeding, remain poorly understood.

Three-dimensional (3D) biomaterial models have emerged as powerful tools for recapitulating key features of the OS tumor microenvironment and investigating tumor biology *in vitro*.^(7),(8)^ Unlike conventional two-dimensional culture, engineered 3D systems provide tumor cells with spatially organized extracellular cues while enabling control over matrix composition, architecture, and mechanical properties. Recent models incorporating collagen, fibrin-based hydrogels, bone-mimetic materials, and engineered bone marrow have demonstrated that 3D culture can reproduce aspects of OS morphology, signaling, tumor–stromal interactions, and therapeutic response that are not adequately captured by traditional monolayer culture.^(9)–(12)^ Our laboratory has similarly demonstrated that culture of OS cells within 3D type I collagen (COL) hydrogels induces resistance to conventional chemotherapies and increases expression of the drug-efflux transporters ABCG2 and ABCC1 compared with two-dimensional culture.^(13)^ These platforms have recapitulated tumor cell phenotypes and treatment responses observed *in vivo*, demonstrating their potential to bridge the gap between reductionist *in vitro* systems and animal models.^(14),(15)^ By reconstructing defined features of the tumor microenvironment under experimentally controlled conditions, biomaterials-based models may therefore serve as New Approach Methodologies (NAMs) for investigating OS biology and therapeutic response,^(16)^ allowing for advancements in these areas without reliance on traditional animal testing models. However, despite increasing biological and material complexity, most 3D OS models remain static and do not reproduce the dynamic mechanical environments encountered by tumor cells during metastatic dissemination.

Dynamic culture systems, including microfluidic platforms, perfusion systems, and bioreactors, have been increasingly used to investigate how fluid flow and shear-associated forces influence cancer cell behavior and model metastasis.^(17)–(19)^ These models have demonstrated that fluid flow can regulate tumor cell migration, extravasation, and metastatic colonization. More complex multi-tissue platforms have enabled tumor cells to disseminate through a circulating fluid compartment and subsequently colonize engineered secondary tissues.^(20)^ Dynamic culture has also recently been incorporated into 3D OS models, including perfusion of OS cells within porous polymeric and bone-mimetic scaffolds to investigate tumor growth, matrix deposition, tumor–immune interactions, and therapeutic response.^(21),(22)^ Yet, these models primarily reproduce dynamic conditions within the primary tumor microenvironment rather than the distinct mechanical and extracellular environments encountered during hematogenous dissemination. How exposure to flow-associated mechanical forces during vascular transit influences subsequent OS cell behavior following metastatic seeding therefore remains poorly understood. Most existing dynamic OS models examine tumor cell responses within a single engineered microenvironment, limiting the ability to determine whether phenotypic changes acquired during vascular transit persist as OS cells transition to the extracellular matrix of a secondary site.^(21)^ *In vivo* models can recapitulate the complete metastatic cascade but provide limited experimental control over individual stages, making it difficult to isolate tumor cell responses during vascular transit from those occurring during subsequent metastatic seeding and outgrowth.^(23)^ A biomaterial platform that sequentially models vascular transit and secondary-site seeding could therefore bridge these approaches by enabling controlled investigation of tumor cell behavior across distinct stages of the metastatic cascade.

In this study, we developed a sequential 3D biomaterial model of OS hematogenous dissemination and metastatic seeding. Highly metastatic OS cells were encapsulated within FIB hydrogels and cultured for 24 hours under either static conditions or dynamic flow using a spinner-flask bioreactor to expose cell-laden constructs to flow-associated mechanical forces. After 24 hours of static or dynamic culture, cell-laden FIB constructs were transferred onto COL hydrogels to model subsequent interaction with the ECM of a secondary-metastatic site and maintained through day 5 of culture. We characterized the FIB biomaterial and evaluated OS cell viability, morphology, proliferative activity, and cellular ATP content during dynamic culture and following transfer to the secondary matrix. By integrating a disease-relevant fibrin matrix, dynamic mechanical stimulation, and sequential exposure to a secondary ECM, this platform establishes a controllable biomaterials-based NAM for investigating OS metastatic dissemination and provides a framework for determining how the microenvironment encountered during vascular transit influences subsequent tumor cell behavior at a metastatic site.

## 2. METHODS

### 2.1 Fibrin and Collagen Hydrogel Formulation and Experimental Setup

Fibrin hydrogels were formulated at a final fibrinogen concentration of 10 mg/mL. Lyophilized bovine plasma fibrinogen (Thermo Fisher Scientific) was reconstituted in 1× phosphate-buffered saline (PBS; Thermo Fisher Scientific) and gently inverted until fully dissolved, to obtain a 20 mg/mL fibrinogen stock solution. FIB hydrogels were prepared by combining 50% (v/v) fibrinogen stock, 40% (v/v) α-minimum essential medium (α-MEM; Thermo Fisher Scientific), and 10% (v/v) thrombin (Sigma-Aldrich), yielding final concentrations of 10 mg/mL fibrinogen and 1 U/mL thrombin. The hydrogel precursor solution (250 µL) was cast into individual wells of a 48-well plate and incubated at 37 °C for 60 min to allow complete gelation. For cell-laden constructs, 143B osteosarcoma cells were incorporated into the precursor solution before gelation, at a final density of 1×10⁶ cells/mL. Following gelation, cell-laden hydrogels were cultured in 250 µL α-MEM supplemented with 10% fetal bovine serum (FBS; Thermo Fisher Scientific) and 1% penicillin–streptomycin (Thermo Fisher Scientific). For acellular experiments, 250 µL of 1× PBS was added following gelation to maintain hydration.

After the 60-min gelation period, FIB hydrogels were carefully transferred with a spatula to 24-well plates to allow unconstrained culture. Culture medium was added to each well, and the hydrogels were maintained at 37 °C for 24 h.

On day 1 (D1), FIB hydrogels were assigned to static or flow conditions. Static hydrogels were transferred to fresh wells of a 24-well plate and cultured in medium supplemented with 6% dextran (*M*r ≈ 60,000 Da; Sigma) to increase medium viscosity and more closely simulate that of blood.^(26)^ For flow conditions, hydrogels were transferred to a spinner flask (Corning) containing 175 mL of medium supplemented with 6% dextran. The spinner flask was operated at approximately 128 rpm for 24 h at 37 °C. Static constructs were maintained under otherwise equivalent culture conditions for the same duration.

On day 2 (D2), FIB hydrogels from the static and flow conditions were transferred onto collagen (COL) hydrogels to model metastatic seeding into a secondary extracellular matrix. COL hydrogels were prepared at a final collagen concentration of 5 mg/mL using TeloCol-10 collagen (Advanced BioMatrix). The collagen stock comprised 80% (v/v) of the final formulation and was combined with 10% (v/v) 10× PBS and 10% (v/v) 0.1 N NaOH. The final pH was adjusted to 7.0-7.4. COL precursor solution (500 µL) was cast into individual wells of a 24-well plate and incubated at 37 °C for 30 min to allow complete gelation. FIB hydrogels previously exposed to static or flow conditions were then placed directly onto the COL hydrogels, permitting degradation of the FIB matrix and subsequent cell migration and seeding into the COL matrix over the following culture period. Culture medium was added to each well, and constructs were maintained at 37 °C for an additional 72 h, through day 5 (D5). Experimental analyses were performed at D1, D2, and D5. **Figure 1** shows an overview of the experimental workflow.

**Figure 1.**
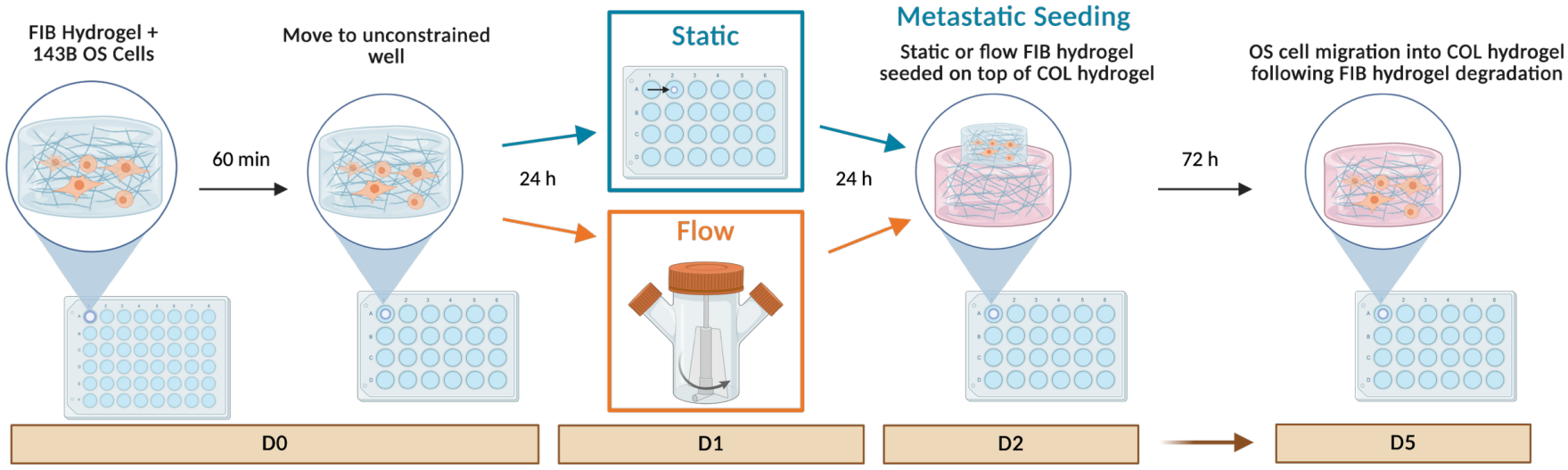
| Schematic of the sequential FIB–COL biomaterial platform for modeling OS vascular transit and metastatic seeding. Human 143B OS cells were encapsulated within 3D FIB hydrogels and allowed to polymerize for 60 min before transfer to unconstrained culture wells on D0. On D1, cell-laden FIB hydrogels were maintained under static conditions or exposed to dynamic flow using a spinner-flask bioreactor for 24 h to model selected features of hematogenous dissemination. On D2, FIB hydrogels from both conditions were transferred onto type I COL hydrogels to model interaction with the ECM of a secondary metastatic site. Constructs were maintained for an additional 72 h through D5, during which FIB hydrogel degradation permits OS cell migration into the underlying COL matrix. Abbreviations: FIB, fibrin; COL, collagen; OS, osteosarcoma; 3D, three-dimensional; ECM, extracellular matrix. Created with BioRender.com.

### 2.2 Flow dynamic characterization

The hydrodynamic conditions within the spinner flask were characterized by calculating the impeller Reynolds number *Re_i_*, a dimensionless parameter used to characterize fluid-flow conditions in stirred vessels.^(24)^ Reynolds-number characterization has previously been applied to quantify hydrodynamic conditions in spinner-flask cell-culture systems across different agitation rates.^(25)^ In this characterization, the impeller Reynolds number was calculated as:

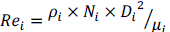

where *ρ_i_* is the fluid density, *N_i_* is the impeller rotational speed, *D_i_* is the impeller diameter, and *μ_i_* is the dynamic viscosity. The culture medium density was approximated as 1.06 g/mL (1060 kg/m³), while its dynamic viscosity was 4.37 mPa·s (0.00437 Pa·s), based on previously measured rheological characterization.^(26)^ The spinner flask was operated at approximately 128 revolutions per minute (rpm), corresponding to *N_i_* = 2.13/*s* and the impeller diameter was 3.97 cm (0.0397 m) based on the manufacturer-reported spinner-flask dimensions. Substitution of these parameters yielded:

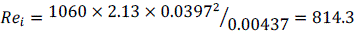

Thus, the experimental spinner-flask condition corresponded to an impeller Reynolds number of approximately 814.3, which correlates to laminar flow.

COMSOL Multiphysics (version 6.4.0.429) was utilized to computationally model time-dependent flow velocity profiles within the spinner flask. The fluid domain was created using spinner flask and impeller dimensions obtained from the product specification sheet. Material properties were applied to the fluid domain based on the culture medium’s dynamic viscosity and density, as described above. The impeller was modeled to rotate at 13.4 radians/s (128 RPM) within the fluid volume, with the surrounding boundaries set to match the spinner flask material. Fluid dynamic settings were chosen to simulate laminar flow. A physics-controlled moving mesh (“coarser” setting) was implemented, and computations were set to record at millisecond intervals for 1 s to capture the development of flow velocity profiles. The computational model outputs produced heat maps illustrating fluid velocity profiles in cm/s.

### 2.3 Dynamic Mechanical Analysis

The viscoelastic properties of fibrin hydrogels were characterized using a Discovery 850 Dynamic Mechanical Analyzer (TA Instruments) equipped with a 40-mm compression clamp. Fibrin hydrogels were formed in 48-well plates and subsequently transferred to the Dynamic Mechanical Analyzer for mechanical characterization under compression. Following application of a conditioning preload, frequency sweeps were conducted at room temperature, 1% oscillatory strain, within the linear viscoelastic region, over a frequency range of 0.1-10 Hz using logarithmically spaced frequencies.

### 2.4 Confocal Reflectance Microscopy

The microarchitecture of acellular FIB hydrogels was visualized using confocal reflectance microscopy. Hydrogels were imaged using a Zeiss LSM 980 confocal microscope (Carl Zeiss Microscopy) equipped with a 40× water-immersion objective and an 80/20 reflection/transmission dichroic mirror. The confocal pinhole was set to 1.5 Airy units, and eight-frame averaging was applied to reduce background noise. Reflectance images were acquired as single optical sections at a consistent imaging plane across hydrogels.

### 2.5 Cell Culture

143B human osteosarcoma cells (CRL-8303; American Type Culture Collection, ATCC) were cultured in α-MEM containing 10% FBS and 1% penicillin-streptomycin. Cells were detached from culture flasks using TrypLE Express (Life Technologies) and used for experiments between passages 4 and 12. Cells were maintained at 37 °C and 5% CO₂ throughout the culture period, with culture medium replaced every other day.

### 2.6 Cell-Laden hydrogel compaction

Images of unconstrained FIB hydrogels containing cells were taken in well plates on D0, D1, and D2 after collecting static and flow conditions. The diameter of each FIB hydrogel was measured using Fiji software. Three measurements were taken along different orientations to minimize measurement bias associated with non-uniform geometry per hydrogel, and four hydrogels were measured per time point.

### 2.7 Live/Dead assay

Cell viability was determined using a Live/Dead kit (Invitrogen). Hydrogels were washed for 5 minutes in 1X PBS and then incubated at 37°C with 4 µM calcein-AM (Ex/Em 494/517 nm) and 4 µM ethidium homodimer-1 (Ex/Em 528/617 nm) in 1X PBS. Samples were washed three times with 1X PBS for 5 minutes each, and then immediately imaged. Images were captured on a confocal microscope (Zeiss Microscopy LSM 980) at 2.5X magnification at single optical sections, consistent across images.

### 2.8 Cell morphology

Cell morphology was assessed by immunocytochemistry (ICC) on D1, D2, and D5 of culture. Hydrogels were washed in 1× PBS for 5 min and fixed with 4% paraformaldehyde at 25 °C for 30 min. Following fixation, hydrogels were washed three times with 1× PBS for 10 min each and permeabilized with 500 µL of 0.1% Triton X-100 in PBS on a rocker at 25 °C for 60 min. Samples were then washed three times with PBS and blocked overnight at 4 °C on a rocker in PBS containing 5% goat serum and 1% bovine serum albumin (BSA).

Nuclei were labeled with DAPI (1:2,000; Thermo Fisher Scientific), microtubules with an Alexa Fluor 488-conjugated β-tubulin antibody (1:200; Cell Signaling Technology), and F-actin at a 1:400 dilution (Thermo Fisher Scientific). Detailed antibody products and dilutions are outlined in **Supplemental Table 1**. Staining reagents were prepared in PBS containing 2.5% goat serum and 1% BSA, and hydrogels were incubated in the staining solution overnight at 4 °C on a rocker. Constructs were subsequently washed three times with PBS for 30 min each.

Samples were imaged using the Zeiss LSM 980 confocal microscope with a 63× oil-immersion objective and Airyscan processing. Z-stacks comprising 10 optical sections spanning a total depth of 10-20 µm were acquired. Maximum-intensity projections were generated from the Z-stacks using Fiji.

### 2.9 Cellular ATP Content

Cellular ATP content was assessed using the CellTiter-Glo® Luminescent Cell Viability Assay (Promega). Hydrogels were transferred to a 48-well plate, and 250 µL of a 1:1 mixture of CellTiter-Glo® reagent and culture medium was added to each well. Samples were incubated for 25 min at 25 °C on a rocker and protected from light. Following incubation, 100 µL of supernatant from each sample was transferred in duplicate to an opaque 96-well plate, and luminescence was measured using a plate reader. Technical duplicate measurements were averaged for each hydrogel, and luminescence values were normalized to D1 values to determine relative changes in cellular ATP content across time points and experimental conditions.

### 2.10 Immunofluorescence Analysis of Cell Proliferation (Ki67 and Nuclear Quantification)

Cell proliferation was assessed by Ki67 immunofluorescence on D2 and D5 of culture. Hydrogels were washed, fixed, permeabilized, and blocked as described above. Nuclei were labeled with DAPI (1:2,00), Ki67 with an Alexa Fluor 488-conjugated Ki67 antibody (1:400; Cell Signaling Technology), and F-actin with Alexa Fluor 647-conjugated phalloidin (1:400). Staining reagents were prepared in PBS containing 2.5% goat serum and 1% BSA, and hydrogels were incubated in the staining solution overnight at 4 °C on a rocker. Hydrogels were subsequently washed three times with PBS for 30 min each.

Samples were imaged using the Zeiss LSM 980 confocal microscope with a 40× water-immersion objective and Airyscan processing. Images were acquired as single optical sections at a consistent imaging plane across hydrogels. Three images were acquired per hydrogel, with four hydrogels analyzed per condition. DAPI and Ki67 channels were separated, and total nuclei and Ki67-positive cells were manually counted using the Fiji Cell Counter plugin. The percentage of Ki67-positive cells was calculated relative to the total number of DAPI-positive nuclei and averaged across hydrogels to determine the proliferative index for each condition at D2 and D5.

### 2.11 Statistical analysis and reproducibility

Statistical analyses were conducted using GraphPad Prism v. 11.1.0. Quantitative data were analyzed using an unpaired two-tailed t-test, an ordinary one-way Analysis of Variance (ANOVA), followed by Tukey’s post hoc analysis, or an ordinary two-way ANOVA, followed by Sidak’s post hoc analysis. Statistical significance was denoted as follows: not significant (ns, p > 0.05), * p < 0.05, ** p < 0.01, *** p < 0.001, and **** p < 0.0001.

## 3. RESULTS

### 3.1 Computational Fluid Dynamics Modeling

To characterize the hydrodynamic environment within the spinner flask, computational fluid dynamics simulations were performed using COMSOL Multiphysics (**Figure 2**). 3D simulations demonstrated the development of fluid motion throughout the modeled domain, with spatial variations in velocity magnitude between the central and peripheral regions of the flask. Velocity distributions were evaluated from 0 to 1 s, with simulated velocities ranging from approximately 0 (dark blue) to 50 cm/s (red) across the displayed color scale. These simulations characterized the bulk fluid dynamics generated by the spinner-flask system, providing a computational description of the dynamic culture environment used for subsequent OS cell experiments.

**Figure 2.**
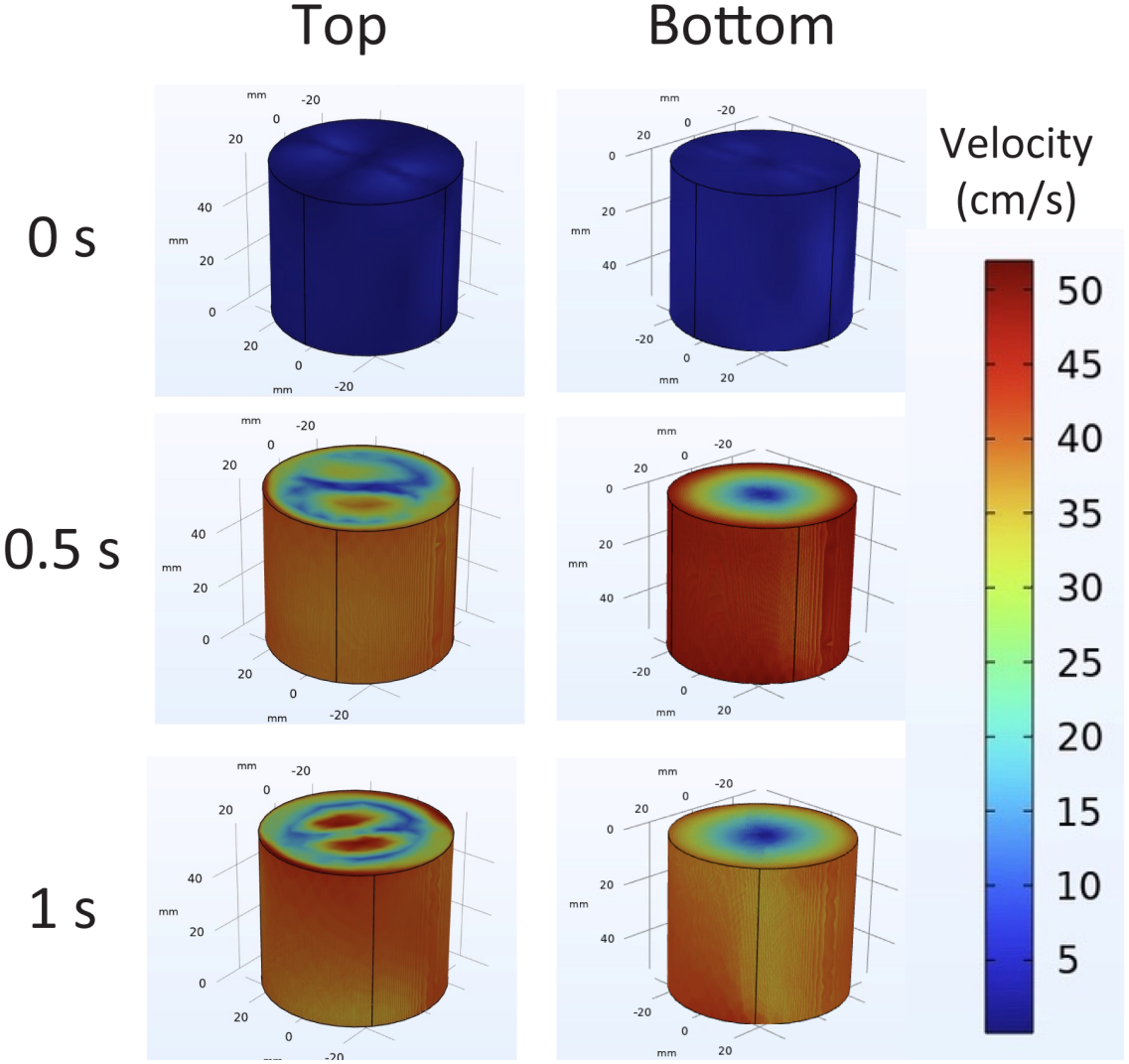
| Computational fluid dynamics modeling of fluid velocity within the spinner-flask bioreactor. 3D computational fluid dynamics simulations were performed using COMSOL Multiphysics to characterize the fluid velocity distribution within the spinner-flask bioreactor under experimental dynamic culture conditions. Simulations were conducted at impeller rotational speed of 128 RPM, corresponding to a calculated Re_i_ of 814.3. Representative velocity magnitude distributions are shown from the top (left) and bottom (right) perspectives of the modeled fluid domain at 0, 0.5, and 1 s. Color gradients represent fluid velocity magnitude, ranging from 0 cm/s (dark blue) to 50 cm/s (red). Simulations demonstrate the development of a spatially heterogeneous velocity field within the spinner flask over time. The computational model represents the fluid domain without incorporating the FIB hydrogels. Abbreviations: 3D = three-dimensional; RPM = revolutions per minute; Re_i_ = impeller Reynold’s number; FIB = fibrin

### 3.2 Fibrin Hydrogel Mechanical Properties and Microarchitecture

To characterize the material properties of the FIB hydrogels, we evaluated their mechanical behavior and fibrillar microarchitecture (**Figure 3**). Following polymerization, FIB hydrogels formed cohesive constructs that could be manipulated without gross structural disruption (**Figure 3A**). Dynamic mechanical analysis was performed to evaluate the viscoelastic properties of the hydrogels after gelation (**Figure 3B**). Frequency sweep measurements demonstrated predominantly elastic behavior, with the storage modulus (G′) consistently exceeding the loss modulus (G″) across a frequency range of 0.1 to 10 Hz (**Figure 3C**). At 1 Hz, the storage modulus was approximately 750 Pa, indicating the formation of a mechanically stable fibrin network.

**Figure 3.**
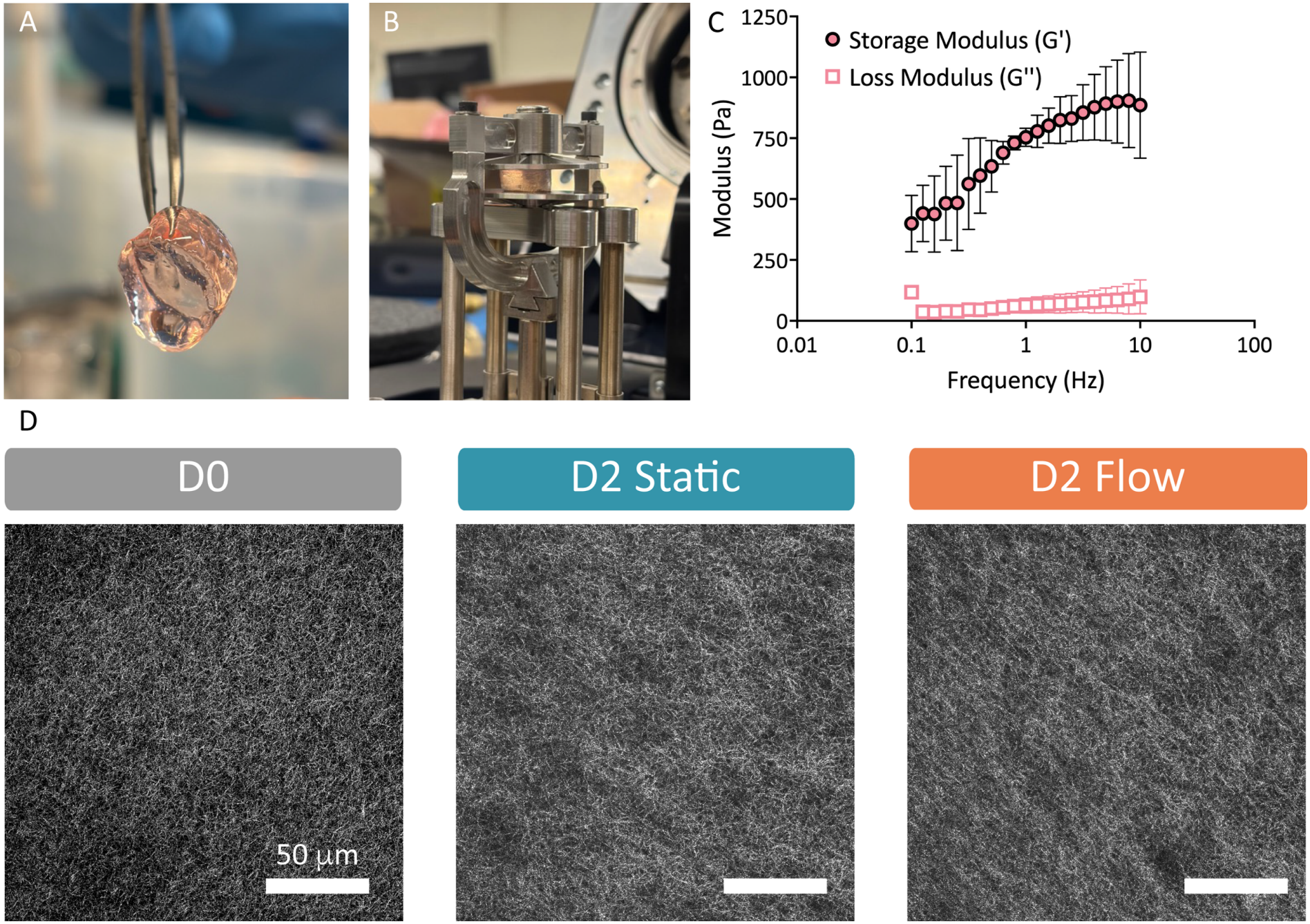
| Mechanical properties and fibrillar microarchitecture of FIB hydrogels under static and flow conditions. (A) Representative photograph of a polymerized FIB hydrogel demonstrating its macroscopic structural integrity. (B) Experimental apparatus used for dynamic mechanical analysis of FIB hydrogels. (C) Frequency-dependent storage modulus (G’) and loss modulus (G’’) measured by dynamic mechanical analysis. Acellular FIB hydrogels exhibited predominantly elastic behavior, with G’ exceeding G’’ across the evaluated frequency range and a storage modulus of approximately 750 Pa at 1 Hz (n = 4 independent hydrogel replicates, mean +/− SD). (D) Representative confocal reflectance microscopy images of acellular FIB hydrogels at D0 and following 24 h of static or dynamic culture at D2. Fibrillar microarchitecture remained evident under both conditions, demonstrating persistence of the interconnected FIB network during dynamic culture. Scale bars = 50 μm. Abbreviations: FIB = fibrin; SD = standard deviation; D0 = Day 0; D2 = Day 2.

We next evaluated whether the fibrillar microarchitecture of the FIB hydrogels was preserved following exposure to static or dynamic culture conditions. Acellular hydrogels were imaged using confocal reflectance microscopy at D0 and following 24 h of static or flow culture at D2 (**Figure 3D**). At D0, FIB hydrogels exhibited a dense, interconnected network of fibrillar structures. Importantly, the fibrillar architecture remained evident following both static and dynamic culture, with interconnected fibrin fibers visible in both conditions at D2. These observations demonstrate that the fibrillar microarchitecture of the FIB hydrogels persisted throughout the 24 h experimental culture period.

### 3.3 Dynamic Culture Increases FIB Hydrogel Compaction

To determine whether dynamic culture influenced the macroscopic structure of FIB hydrogels, we evaluated hydrogel compaction following 24 h of static or flow culture. Representative photographs demonstrated that FIB hydrogels maintained their overall structural integrity under both conditions, although hydrogels exposed to flow exhibited greater reductions in diameter compared to static controls (**Figure 4**). To quantify these changes, hydrogel diameter was measured at D0 and D2, with measurements normalized to the initial diameter of each hydrogel. Following 24 h of culture, hydrogels maintained under static conditions exhibited a normalized diameter of approximately 0.94 ± 0.06 (mean ± SD), compared to 0.79 ± 0.08 under flow conditions. This corresponded to an approximately 6% reduction in diameter under static conditions and a 21% reduction under flow conditions, representing significantly greater compaction following dynamic culture. Despite these dimensional changes, FIB hydrogels remained macroscopically intact following flow exposure, supporting their compatibility with the dynamic culture platform.

**Figure 4.**
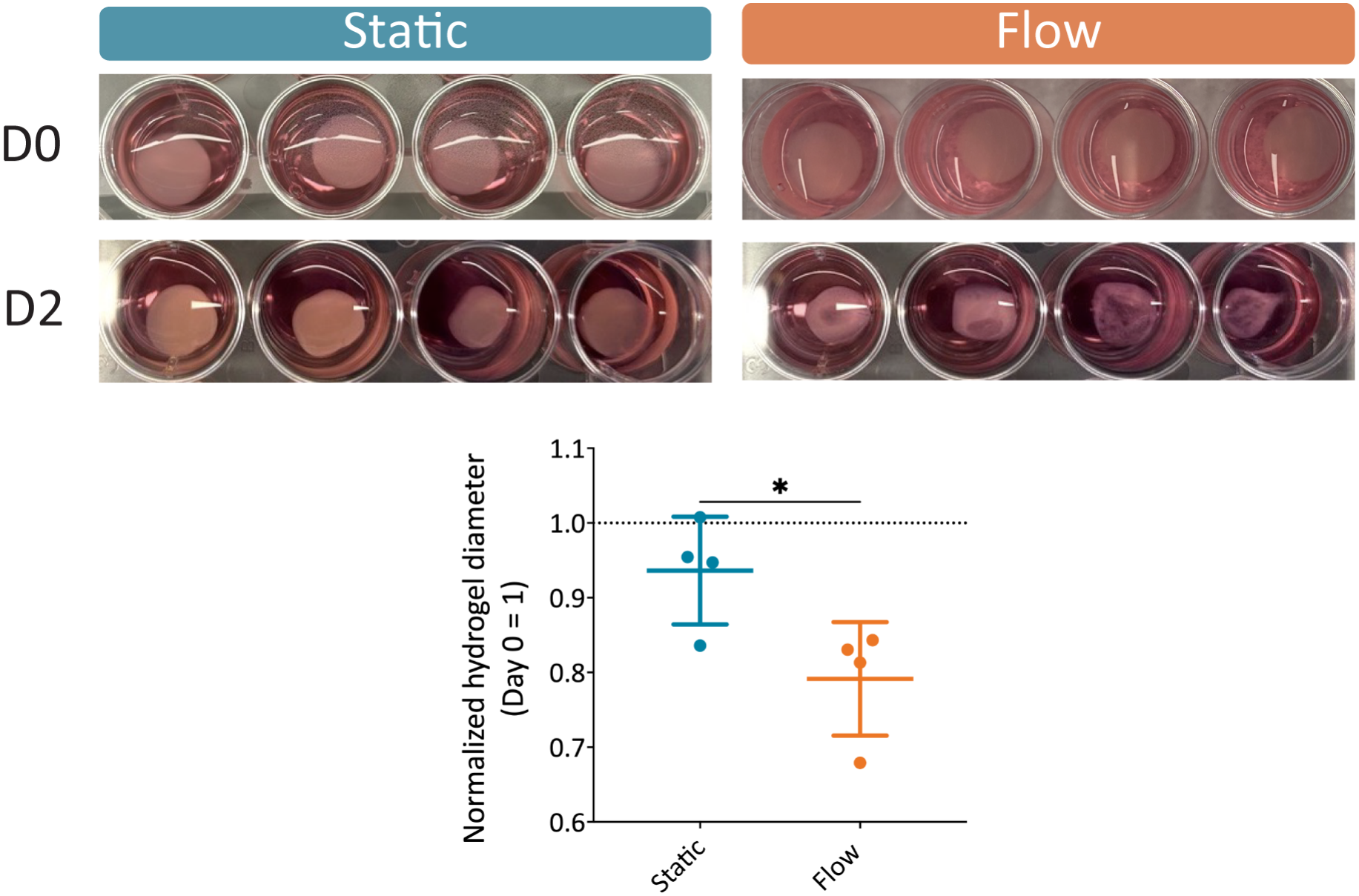
| Dynamic flow culture increases FIB hydrogel compaction. Representative photographs (top) of FIB hydrogels at D0 and following 24 h of static or dynamic flow culture at D2. Quantification of normalized hydrogel diameter (bottom), calculated by dividing the diameter at D2 by the initial diameter at D0 (n = 4 independent hydrogel replicates, mean +/− SD, t-test, * p < 0.05). Abbreviations: FIB = fibrin; D0 = Day 0; D2 = Day 2; SD = standard deviation.

### 3.4 OS Cells Maintain High Viability Throughout the Sequential FIB-COL Culture

Live/Dead staining was performed at D1, D2, and D5 of culture (**Figure 5**). At D1, following encapsulation within FIB hydrogels, 143B cells exhibited predominantly green fluorescence, indicating a high proportion of viable cells, with relatively few red-stained dead cells. Following 24 h of static or dynamic flow culture at D2, both conditions continued to exhibit widespread green staining and limited red staining, indicating that cell viability was maintained following exposure to dynamic culture. At D5, following transfer of FIB constructs onto COL hydrogels and an additional 72 h of culture, cells remained alive after both static and flow conditions. Collectively, these qualitative observations demonstrate that 143B OS cells remained predominantly viable throughout the sequential culture platform, including dynamic flow exposure and subsequent interaction with the COL matrix.

**Figure 5.**
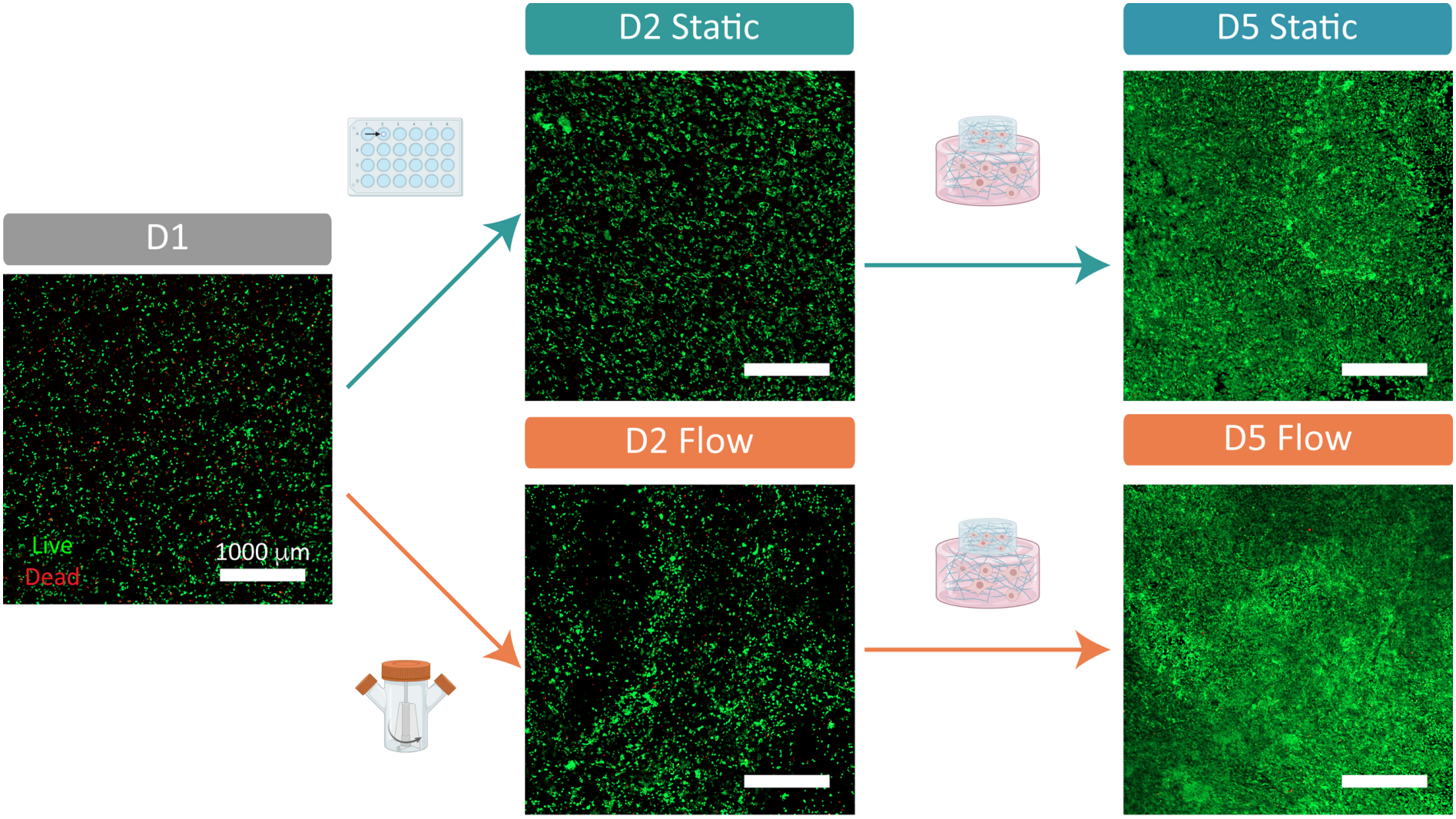
| OS cells maintain high viability throughout sequential FIB-COL culture. Representative Live/Dead fluorescence microscopy images of 143B OS cells encapsulated within FIB hydrogels at D1, following 24 h of static or dynamic flow culture at D2, and following an additional 72 h of culture after transfer onto COL hydrogels at D5. Live cells are indicated by green staining, while dead cells are indicated by red staining. Scale bars = 1,000 μm. Abbreviations: OS = osteosarcoma; FIB = fibrin; COL = collagen; D1 = Day 1; D2 = Day 2; D5 = Day 5.

### 3.5 Dynamic Flow Culture Alters Osteosarcoma Cell Morphology During Sequential Fibrin–Collagen Culture

Changes in OS cell morphology throughout sequential FIB-COL culture were assessed by staining cell nuclei (DAPI) and cytoskeletal components (β-tubulin, and F-actin) (**Figure 6**). At D1, cells encapsulated within FIB hydrogels exhibited an elongated, spread morphology with prominent cytoskeletal organization. Following 24 h of static culture at D2, cells maintained a similarly elongated morphology, with visible β-tubulin and F-actin networks extending throughout the cytoplasm. In contrast, cells exposed to dynamic flow exposure exhibited a predominantly rounded morphology, with reduced cellular spreading and a more compact distribution of cytoskeletal staining. At D5, following transfer of FIB hydrogels onto COL hydrogels and subsequent migration into the underlying matrix, cells from both static and flow conditions exhibited spread morphologies with organized β-tubulin and F-actin networks. These observations demonstrate distinct morphological differences immediately following dynamic culture whereby cells become rounded and lose contacts but adopt a spread morphology after metastatic seeding within the COL matrix.

**Figure 6.**
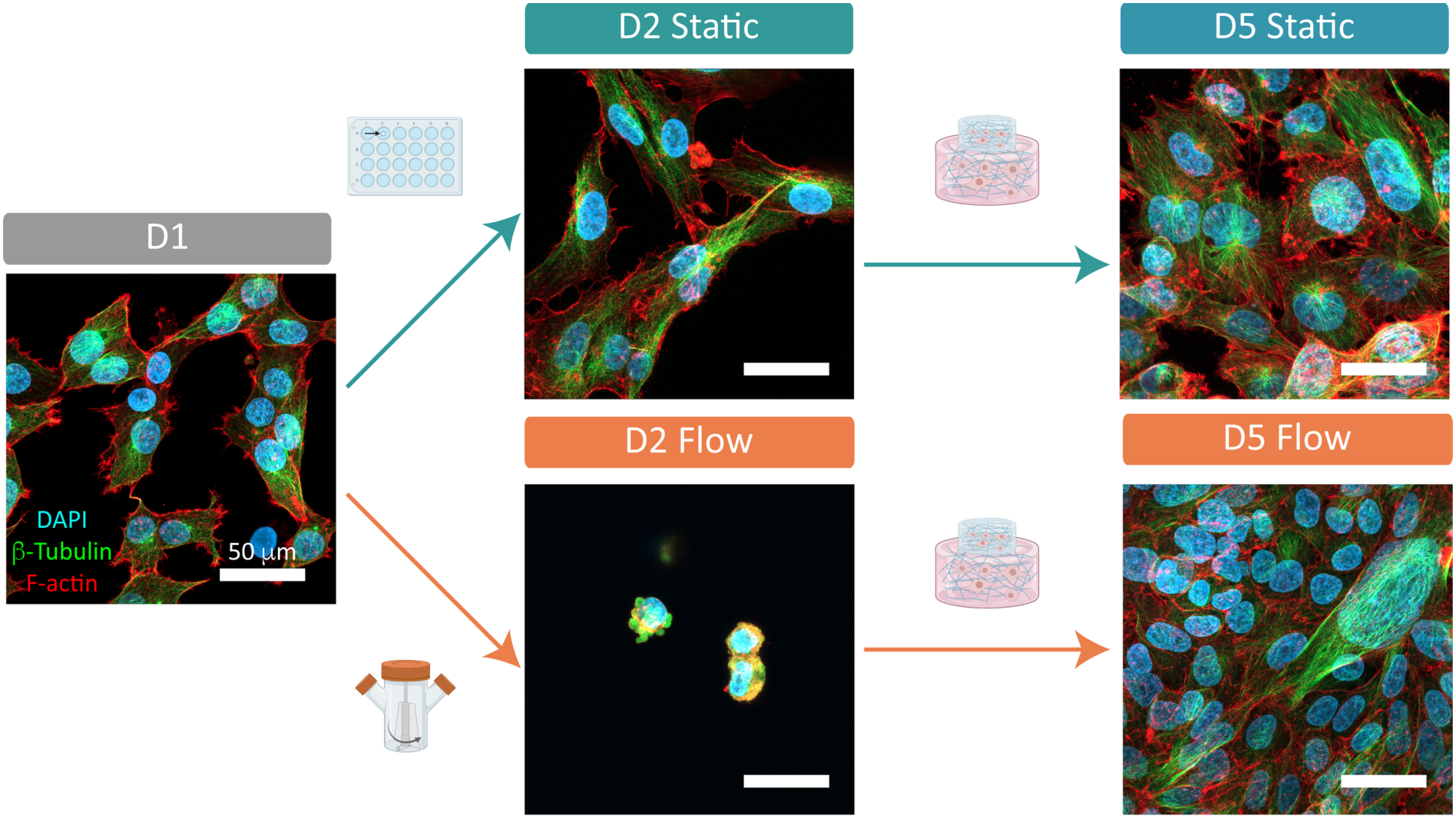
| Dynamic flow culture alters OS cell morphology during sequential FIB–COL culture. Representative confocal fluorescence microscopy images of 143B OS cells at D1 following encapsulation within FIB hydrogels, at D2 following 24 h of static or dynamic flow culture within FIB hydrogels, and at D5 following an additional 72 h of culture after transfer onto COL hydrogels. At D2, cells maintained under static conditions exhibited elongated morphologies with prominent cytoskeletal organization, whereas cells exposed to dynamic flow appeared predominantly rounded with reduced spreading. At D5, cells visualized within COL hydrogels exhibited spread morphologies and organized cytoskeletal networks under both conditions. Nuclei were stained with DAPI (blue), β-tubulin is shown in green, and F-actin is shown in red. Scale bars = 50 µm. Abbreviations: OS = osteosarcoma; FIB = fibrin; COL = collagen; D1 = Day 1; D2 = Day 2; D5 = Day 5.

### 3.6 Prior Flow Exposure Influences OS Cell Behavior Following COL Seeding

To investigate cellular responses to dynamic flow exposure and subsequent COL seeding, OS cells were evaluated for Ki67 expression (a marker of cellular proliferation), nuclear abundance, and cellular ATP content at D2 and D5. Representative immunofluorescence images demonstrated Ki67-positive nuclei under both static and flow conditions at D2 within FIB hydrogels and at D5 within COL hydrogels (**Figure 7**). At D2, substantially fewer nuclei were observed within FIB hydrogels following flow exposure compared to static culture, although the remaining cells exhibited Ki67 positivity. At D5, cells visualized within COL hydrogels exhibited greater nuclear abundance following prior flow exposure compared to static controls.

**Figure 7.**
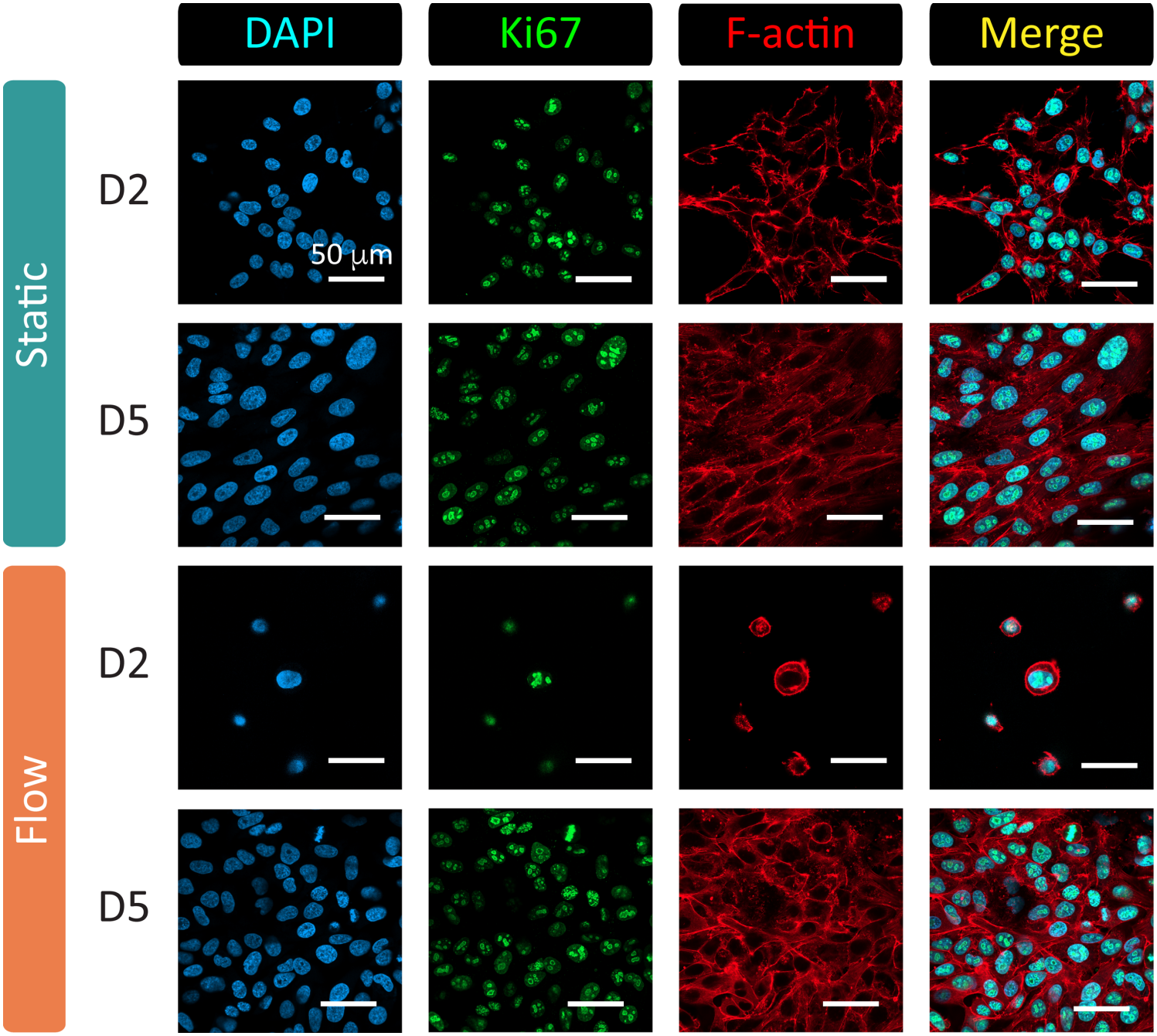
| Ki67 expression in OS cells during sequential FIB–COL culture under static and dynamic flow conditions. Representative confocal fluorescence microscopy images of 143B OS cells following 24 h of static or dynamic flow culture at D2 within FIB hydrogels and following an additional 72 h of culture after transfer onto COL hydrogels at D5. Nuclei were stained with DAPI (blue), Ki67 is shown in green, and F-actin is shown in red. Merged images illustrate the distribution of Ki67-positive nuclei and cellular cytoskeletal organization under each condition. Scale bars = 50 µm. Abbreviations: OS = osteosarcoma; FIB = fibrin; COL = collagen; D2 = Day 2; D5 = Day 5.

Quantification of Ki67 expression demonstrated a high proportion of Ki67-positive cells at D2 under both static and flow conditions, with approximately 95% and 100% positivity, respectively (**Figure 8A**). At D5, the proportion of Ki67-positive cells was significantly lower following prior flow exposure compared to static culture (approximately 74% versus 87%, respectively; p < 0.05). Quantification of DAPI-positive nuclei per imaging field revealed significantly fewer nuclei following flow exposure at D2 compared to static culture (approximately 4 versus 68 nuclei per field; p < 0.0001. **Figure 8B**). In contrast, at D5, significantly more nuclei were observed within COL hydrogels following prior flow exposure compared to static controls (approximately 125 versus 70 nuclei per field; p < 0.001).

**Figure 8.**
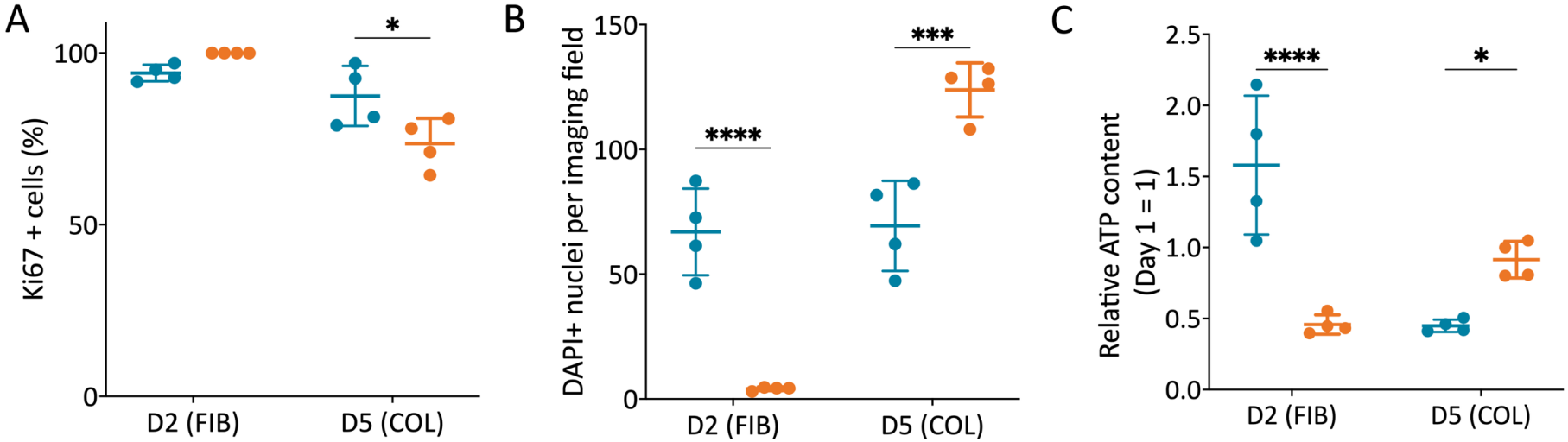
| Dynamic flow culture alters OS cell Ki67 expression, nuclear abundance, and ATP content during sequential FIB-COL culture. (A) Quantification of Ki67-positive cells as a percentage of total DAPI-positive nuclei at D2 within FIB hydrogels and at D5 within COL hydrogels following static or dynamic flow culture (n = 4 independent hydrogels per condition). (B) Quantification of DAPI-positive nuclei per imaging field at D2 within FIB hydrogels and at D5 within COL hydrogels following static or dynamic flow culture. For immunofluorescence quantification, three imaging fields were analyzed per hydrogel and averaged at the hydrogel level (n = 4 independent hydrogels per condition). (C) Relative cellular ATP content measured using CellTiter-Glo at D2 and D5, normalized to D1 measurements (n = 4 independent hydrogels per condition). Teal represents static culture and orange represents dynamic flow culture. Individual data points represent hydrogel replicates, and data are presented as mean +/− SD. Statistical comparisons were performed between static and flow conditions within each timepoint with a two-way ANOVA with Sidak’s post-hoc analysis. * p < 0.05, *** p < 0.001, **** p < 0.0001. Abbreviations: OS = osteosarcoma; FIB = fibrin; COL = collagen; D2 = Day 2; D5 = Day 5; SD = standard deviation; ANOVA = analysis of variance.

Cellular ATP content was assessed using CellTiter-Glo and normalized to D1 measurements (**Figure 8C**). At D2, flow-exposed constructs exhibited significantly lower relative ATP content compared to static controls (approximately 0.45 versus 1.58; p < 0.0001). Conversely, at D5, constructs previously exposed to flow exhibited significantly greater relative ATP content compared to static controls (approximately 0.92 versus 0.44; p < 0.05). Collectively, these findings demonstrate that dynamic flow exposure is associated with distinct cellular responses during sequential FIB–COL culture, characterized by reduced nuclear abundance and ATP content immediately following flow exposure and greater nuclear abundance and ATP content during the subsequent collagen-seeding phase, despite a lower proportion of Ki67-positive cells.

## 4. DISCUSSION

OS metastasis remains a major challenge in the treatment of pediatric and adolescent bone tumors, with pulmonary dissemination accounting for most disease-related mortality. Although considerable progress has been made in developing physiologically relevant models of the OS tumor microenvironment, the intermediate stages of metastatic dissemination remain difficult to investigate experimentally. In this study, we developed a sequential 3D FIB-COL biomaterial platform that integrates dynamic culture with subsequent exposure to a secondary ECM. By combining a provisional FIB matrix, a defined period of flow-associated mechanical stimulation, and subsequent COL culture, this system provides a reductionist approach to investigating OS cell behavior across distinct stages of the metastatic cascade. Rather than attempting to recreate the entire metastatic process, the platform enables experimental separation of dynamic exposure from subsequent cell–matrix interactions, providing a complementary approach to existing *in vitro* and *in vivo* models.

Biomaterials-based OS models have traditionally focused on recapitulating the structural, biochemical, and mechanical properties of the primary bone tumor microenvironment. Engineered bone marrow systems, mineralized scaffolds, and 3D hydrogels have demonstrated that ECM composition and tissue architecture influence OS cell behavior and therapeutic response. Griffin and colleagues developed an engineered bone marrow model that incorporated physiologically relevant cellular and matrix components to investigate primary bone cancer biology and drug screening.^(9)^ Incorporation of hydroxyapatite into a 3D gelatin-based scaffold influenced OS cell phenotype and informed therapeutic evaluation.^(15)^ Similarly, in another study, the same group demonstraetd scaffold material selection affects OS phenotype and drug responses, emphasizing that biomaterial composition is an active determinant of cellular behavior rather than simply a structural support.^(14)^ Our laboratory has also demonstrated that culture within 3D type I COL hydrogels promotes chemoresistance and increased expression of drug-efflux transporters compared with conventional two-dimensional culture.^(13)^ Collectively, these studies establish the importance of engineering disease-relevant ECM environments. However, these models primarily investigate tumor cells within a single matrix environment and generally do not address how prior exposure to dynamic conditions influences cellular behavior after transition to a different ECM.

More recent OS models have incorporated dynamic culture to better reproduce mechanical and transport-related features of the tumor microenvironment. Recent work utilized poly(L-lactic acid) scaffolds with varying pore architectures and cultured SaOS-2 cells under static and perfusion conditions, demonstrating the importance of scaffold morphology and dynamic culture for cellular growth and matrix deposition.^(21)^ In a related approach, an OS-on-a-chip system incorporating decellularized OS-derived ECM, bone marrow stromal cell-derived extracellular vesicles, and microfluidic circulation was developed to reproduce aspects of tumor–matrix interactions and evaluate therapeutic responses.^(27)^ Bioprinted microfluidic OS models also combined tumor and stromal components with dynamic culture to investigate drug responses within increasingly complex engineered microenvironments.^(28)^ This approach was further extended by incorporating tumor-associated macrophages into an OS-on-a-chip system to investigate interactions between tumor cells and the immune microenvironment.^(22)^ These platforms provide greater biological complexity than conventional hydrogel culture and enable investigation of transport, stromal signaling, and treatment response under dynamic conditions. However, their primary objective is to recreate the local tumor microenvironment rather than the sequential transition between vascular dissemination and secondary-site seeding. Our approach addresses a different experimental question by separating the dynamic culture phase from subsequent interaction with a distinct ECM.

Experimental models specifically investigating OS metastatic dissemination have employed complementary strategies to study circulating tumor cell behavior, endothelial interactions, and metastatic colonization. Studies comparing highly metastatic LM8 cells with their parental Dunn OS counterparts have used suspension culture, 3D collagen matrices, and transendothelial migration assays to investigate biological features associated with pulmonary metastasis.^(29)^ These approaches enable investigation of individual metastatic processes and have implicated pathways such as vascular endothelial growth factor signaling in metastatic progression. Microfluidic platforms provide additional opportunities to examine OS migration and invasion within defined extracellular environments, including studies investigating how acidic microenvironments and stromal-cell signaling influence invasive behavior.^(30)^ More broadly, engineered microvascular models have enabled direct observation of tumor cell arrest, endothelial transmigration, and early metastatic colonization. Such platforms offer advantages for reproducing vascular geometry, endothelial barriers, and controlled perfusion, whereas the present FIB–COL model emphasizes the relationship between an initial dynamic matrix environment and subsequent cellular responses within a secondary ECM. These approaches are therefore complementary, with different systems providing experimental access to distinct components of the metastatic cascade.

*In vivo* models remain essential for studying OS metastasis within an intact biological environment. Orthotopic and genetically engineered mouse models reproduce aspects of primary tumor development, interactions with host tissues, and pulmonary metastatic progression, while experimental metastasis models commonly introduce tumor cells directly into the circulation.^(23)^ However, intravenous injection bypasses the early stages of invasion and intravasation, and the contributions of vascular transit, extravasation, and secondary-site adaptation can be difficult to distinguish from endpoint measurements of metastatic burden. Other work demonstrated that intratibial injection can introduce OS cells directly into the pulmonary circulation, potentially complicating the interpretation of metastasis as a spontaneous process.^(31)^ Zebrafish xenograft models provide an alternative approach that permits direct visualization of circulating tumor cells and their interactions with the vasculature. One zebrafish model investigated extravasation of circulating canine OS cell clusters and identified molecular programs associated with successful extravasation, including changes in ECM-related signaling.^(32)^ Although these *in vivo* models provide a level of physiological complexity that cannot be reproduced by simplified biomaterial systems, they offer less independent control over the mechanical and extracellular conditions encountered during successive stages of dissemination. The present platform provides an experimentally accessible system in which these environmental transitions can be manipulated and evaluated separately.

The selection of FIB as the initial matrix represents an important biological feature of the platform. FIB deposition has been implicated in hematogenous metastasis, where coagulation-associated matrices may facilitate tumor cell survival and interactions with host tissues. Palumbo and colleagues demonstrated that fibrinogen contributes to the metastatic potential of circulating tumor cells, supporting a role for the coagulation system during metastatic establishment.^(6)^ The incorporation of a FIB hydrogel therefore provides a provisional matrix relevant to aspects of vascular dissemination while allowing the cells to be maintained within a defined 3D environment. The hydrogels exhibited predominantly elastic mechanical behavior and retained visible fibrillar architecture following dynamic culture, despite increased macroscopic compaction. The spinner-flask system generates a heterogeneous flow environment rather than the uniform, spatially defined shear conditions achievable in some microfluidic devices. Consequently, this model should not be interpreted as reproducing physiological vascular shear stress or the free circulation of individual tumor cells. Instead, it provides a simplified system for examining the effects of dynamic fluid exposure on OS cells embedded within a provisional ECM.

An interesting observation from the present study was that the cellular responses following dynamic culture differed from those observed during subsequent COL culture. Immediately following flow exposure, cells remaining within FIB hydrogels exhibited reduced spreading and lower nuclear abundance compared with static controls. However, following transfer to COL hydrogels and migration of OS cells into the COL matrix, constructs previously exposed to flow demonstrated greater nuclear abundance within the imaged COL regions and higher relative ATP content, despite a lower percentage of Ki67-positive cells. These findings raise the possibility that prior dynamic exposure influences subsequent cell–matrix interactions or the composition of the cellular population entering the secondary matrix. Nevertheless, several interpretations remain possible. Differences in cell retention during dynamic culture could alter the number or characteristics of cells available for subsequent COL seeding, while differences in migration, survival, or cell-cycle state could contribute to the D5 observations. Furthermore, Ki67 positivity does not directly measure proliferation rates, and ATP content cannot independently distinguish cell abundance from metabolic activity. Because D2 and D5 measurements were obtained from different matrix compartments, the findings should not be interpreted as direct evidence of increased proliferation or metastatic colonization. Future studies incorporating longitudinal cell tracking, quantitative migration assays, and measurements of cell recovery will be needed to determine the mechanisms underlying these responses.

The modular nature of the FIB–COL platform provides several opportunities to investigate the biological mechanisms underlying OS metastatic dissemination and colonization. An important future direction will be to determine how OS cell states change during distinct stages of the metastatic cascade. Recent work by Sweet-Cordero and colleagues identified transcriptionally distinct early osteoblast-derived and late osteoblast-derived OS cell states, highlighting the importance of cellular differentiation programs and intratumoral heterogeneity in OS biology.^(33)^ Incorporating transcriptomic analyses at baseline, following dynamic flow exposure, and after secondary-matrix seeding could determine whether these distinct microenvironmental conditions are associated with changes in OS cell-state programs or selection of particular cellular populations. Additionally, the platform could be used to investigate how flow exposure and subsequent metastatic seeding influence sensitivity to conventional chemotherapeutic agents, including doxorubicin, cisplatin, and methotrexate. Evaluating therapeutic responses at individual stages would help determine whether exposure to distinct mechanical and extracellular environments alters drug sensitivity during metastatic progression. Another important direction will be to compare highly metastatic,non-metastatic OS cell lines, and patient-derived xenograft models to determine whether intrinsic metastatic potential influences cellular responses to dynamic culture and subsequent ECM interactions. Such comparisons could identify phenotypic and molecular characteristics associated with survival during flow exposure and successful secondary-matrix seeding. Finally, the modular design of this system enables the development of more physiologically relevant secondary-site models that recapitulate the ECM composition and cellular complexity of the lung and bone microenvironments. Incorporating tissue-specific matrix components together with endothelial, stromal, and immune cells could enable investigation of how OS cells interact with distant metastatic niches following flow exposure. Collectively, these approaches would extend the current platform beyond its initial engineering and feasibility characterization toward a mechanistically informative NAM for investigating OS metastatic progression, cell-state plasticity, and therapeutic response.

## 5. CONCLUSION

In this study, we developed a sequential 3D FIB–COL biomaterial platform to investigate OS cell behavior during dynamic flow exposure and subsequent metastatic seeding. FIB hydrogels maintained their structural integrity during dynamic culture and supported viable OS cells throughout the experimental period. Dynamic flow exposure was associated with altered cellular morphology and decreased ATP content within FIB hydrogels. Following subsequent culture within COL hydrogels, cells previously exposed to flow exhibited greater ATP content despite a lower proportion of Ki67-positive cells, highlighting distinct cellular responses across sequential microenvironments. By integrating dynamic culture with controlled transitions between ECM environments, this platform provides a complementary approach to existing static 3D, microfluidic, and *in vivo* OS models. Future incorporation of additional OS patient-derived cell lines and tissue-specific metastatic microenvironments will enable investigation of the molecular mechanisms underlying metastatic dissemination and therapeutic resistance. Collectively, this study establishes a biomaterials-based NAM technology for investigating OS cell responses during the intermediate stages of metastatic progression.

## CRediT author statement

**Haley Neumiller:** Conceptualization, Data Curation, Formal analysis, Investigation, Methodology, Project administration, Validation, Supervision, Visualization, Formal Analysis, Writing – Original Draft, Writing – Review & Editing. **Avery Nguyen**: Data Curation, Formal Analysis, Investigation, Methodology, Writing – Review & Editing. **Nikolaos Pipis**: Data Curation, Formal Analysis, Investigation, Methodology, Writing – Original Draft, Writing – Review & Editing, Visualization. **Sriya Sagi**: Investigation, Methodology, Writing – Review & Editing. **Gisele Charpentier**: Investigation, Methodology, Writing – Review & Editing. **Mackenzie Burr**: Investigation, Writing – Review & Editing; **Rameshwar Rao:** Conceptualization, Data Curation, Formal analysis, Funding acquisition, Investigation, Methodology, Project administration, Validation, Supervision, Writing – Original Draft, Writing – Review & Editing.

## Acknowledgements

This work was funded in part by the Seattle Children’s Research Institute Excellence in Research New Investigator Award (RRR), MIB Agents OutSmarting Osteosarcoma Young Investigator (YI) Hope Award (RRR), Kuni Foundation Imagination Grant for Cancer Research (RRR), Hyundai Hope on Wheels Young Investigator Award (RRR), the Kuni Foundation Discovery Grant for Cancer Research (RRR), and the University of Washington School of Medicine Independent Investigative Inquiry Discovery Program (MB). This content is solely the responsibility of the authors and does not necessarily represent the official views of the funding agencies.

The authors would like to thank Professor Patrick Boyle for his insightful discussions throughout this project.

The authors dedicate this work to OS patient CWM.

Figure 1: Created in BioRender. Neumiller, H. (2027) https://BioRender.com/eu9eslw

## Data availability statement

Raw data related to this paper will be uploaded to the Dryad public database after acceptance and completion of all revision experiments. Data will be accessible at DOI (https://doi.org/10.5061/dryad.w3r228128).

