## Supplemental Files for "Engineering a Dynamic 3D Fibrin-Based Model of Osteosarcoma Hematogenous Dissemination and Metastatic Seeding"

Running Title: Dynamic 3D Model of OS Metastasis

Haley M. Neumiller^1^, Avery G. Nguyen^1^, Nikolaos Pipis^1^, Sriya Sagi^1^, Gisele Charpentier^1^, Mackenzie Burr^2^, Rameshwar R. Rao^1,3^*

H.M. Neumiller ([haley.neumiller@seattlechildrens.org](mailto:haley.neumiller@seattlechildrens.org))

A.G. Nguyen ([anguye55@uw.edu](mailto:anguye55@uw.edu))

N. Pipis ([Nikolaos.pipis@seattlechildrens.org](mailto:Nikolaos.pipis@seattlechildrens.org))

S. Sagi ([sriya.sagi@seattlechildrens.org](mailto:sriya.sagi@seattlechildrens.org))

G. Charpentier ([gcharp@umich.edu](mailto:gcharp@umich.edu))

M. Burr ([burrm1@uw.edu](mailto:burrm1@uw.edu))

R.R. Rao ([ram.rao@seattlechildrens.org](mailto:ram.rao@seattlechildrens.org))

1. Ben Towne Center for Childhood Cancer and Blood Disorders Research, Seattle Children’s Research Institute, Seattle, WA, 98101, USA

2. University of Washington School of Medicine, Seattle, WA, 98105, USA.

3. Division of Pediatric Hematology, Oncology, Bone Marrow Transplant, and Cellular Therapies, Department of Pediatrics, University of Washington School of Medicine, Seattle, WA, 98105, USA

* Corresponding author

**Supplementary Tables**

**Table S1.** Antibodies used for imaging. Abbreviations: ICC = immunocytochemistry

| **Target** | **Host Species** | **Supplier** | **Catalog Number** | **Dilution** |
| --- | --- | --- | --- | --- |
| DAPI |  | Thermo Fisher Scientific | D1306 | ICC: 1:2,000 |
| Phalloidin Alexa Fluor 647 |  | Thermo Fisher Scientific | A30107 | ICC: 1:400 |
| Beta-Tubulin Alexa Fluor 488 | Rabbit | Cell Signaling Technology | 3623S | ICC: 1:200 |
| Ki67 Alexa Fluor 488 | Rabbit | Cell Signaling Technology | 11882T | ICC: 1:400 |
